# Functional Redundancy in DNA Interstrand Crosslink Repair Revealed by *FAN1-SNM1A* Double Knockout Mice

**DOI:** 10.64898/2026.12.01.770544

**Authors:** Christian Saffran, Ryan R. White, Benjamin A. Harrison, Catherine L.W. Miller, Penelope D. Ruiz, Peiyi Liu, Ileana C. Miranda, Tom F. Wiley, Agata Smogorzewska

## Abstract

The nuclease FAN1 processes DNA interstrand crosslinks (ICLs) in vitro, and germline FAN1 deficiency in humans causes karyomegalic interstitial nephritis, a chronic kidney disease accompanied by karyomegaly in the kidney and liver. Although FAN1-deficient mammalian cells are sensitive to ICL-inducing agents, *Xenopus* egg extracts lacking FAN1 support normal ICL processing, suggesting compensation by another nuclease, most plausibly SNM1A/DCLRE1A, which can also process ICLs. Here we characterize *Fan1*^−/−^ *Snm1a*^−/−^ mice and cells. Double-knockout mouse embryonic fibroblasts are more sensitive to ICL-inducing agents than Fanconi anemia pathway-deficient cells, with increased chromosomal aberrations and reduced survival. *Fan1*^−/−^ *Snm1a*^−/−^ mice show more pronounced karyomegaly in the kidney and liver than either single knockout. They do not, however, develop anemia or bone marrow failure under standard housing conditions, and show only mild hematopoietic dysfunction when hematopoietic stem cells are stressed. FAN1 and SNM1A therefore act redundantly in ICL repair, with tissue consequences restricted largely to the kidney and liver.

## Introduction

Threats to genome stability are not distributed uniformly across cells. Tissues that filter genotoxic metabolites from the blood, such as the kidney, or that generate high levels of reactive metabolites, such as the liver, may face correspondingly greater or more specialized genoprotective demands. The phenotypes of DNA interstrand crosslink (ICL) repair deficiencies illustrate this principle. ICLs stall the replication and transcription machineries, and when left unrepaired they give rise to aberrant DNA double-strand breaks, chromosomal aberrations, mutagenesis, and cell death (Semlow and Walter, 2021). Deficiency of ICL repair affects multiple organs including the bone marrow, kidneys, and liver, and may lead to cancer predisposition.

With the exception of the TRAIP/NEIL3 pathway, ICL repair depends on the activity of nucleases to permit lesion bypass by unhooking crosslinks and to enable repair of the resulting DNA double-strand break intermediates (Deans and West, 2011; Kottemann and Smogorzewska, 2013; Semlow et al., 2016; Wu et al., 2019). Several nucleases have been implicated in ICL processing, including XPF/FANCQ, MUS81, SLX1, FAN1, SNM1A, and the MLH1-PMS2 heterodimer (Fekairi et al., 2009; Kato et al., 2017; Kim et al., 2013; Klein Douwel et al., 2014; Kratz et al., 2010; Kuraoka et al., 2000; MacKay et al., 2010; Munoz et al., 2009; Niedernhofer et al., 2006; Smogorzewska et al., 2010; Svendsen et al., 2009; Wang et al., 2011). Three of these, XPF, MUS81, and SLX1, are recruited to ICLs by the SLX4/FANCP scaffold protein following the monoubiquitylation of FANCD2 and FANCI (Hoogenboom et al., 2019). Deficiency of XPF, SLX4, FANCD2, FANCI, or any of the 19 other proteins of the Fanconi anemia DNA repair pathway gives rise to Fanconi anemia (FA), which is characterized by congenital malformations, bone marrow failure, and predisposition to malignancies, particularly acute myeloid leukemia (AML) and squamous cell carcinoma (Alter et al., 2018; Bogliolo et al., 2013; Deans and West, 2011; Harrison et al., 2025; Kim et al., 2011; Kim et al., 2013; Klein Douwel et al., 2014; Kottemann and Smogorzewska, 2013; Smogorzewska et al., 2007; Stoepker et al., 2011; Timmers et al., 2001; Webster et al., 2022).

FANCD2 and FANCI Associated Nuclease 1 (FAN1) is a 5′ flap endonuclease with 5′ to 3′ exonuclease activity capable of unhooking ICLs downstream of a nick or flap *in vitro* (Pizzolato et al., 2015; Wang et al., 2014). Loss of FAN1 sensitizes cells and bone marrow to ICL-inducing agents (Smogorzewska et al., 2010; Thongthip et al., 2016). FAN1 interacts with MLH1 through its MLH1-interacting peptide domain (MIP-box) and has been shown to bind monoubiquitylated FANCD2 via its UBZ domain. However, even a FAN1 UBZ domain mutant, which is unable to interact with FANCD2, localizes to ICLs through its SAF-A/B, Acinus, and PIAS (SAP) domain and the UBZ domain is dispensable for ICL resistance (Chaudhury et al., 2014; Goold et al., 2021; Kratz et al., 2010; Lachaud et al., 2016a; Smogorzewska et al., 2010). Consistent with these findings, FAN1 deficiency in humans does not give rise to Fanconi anemia. Rather, loss-of-function mutations in *FAN1* cause a chronic, heritable kidney disorder called karyomegalic interstitial nephritis (KIN), which usually manifests in the third or fourth decade of life and progresses to end-stage renal disease (Isnard et al., 2016; Mihatsch et al., 1979; Spoendlin et al., 1995; Zhou et al., 2012). KIN is characterized by karyomegaly and polyploid nuclei in multiple organs, impaired liver function, and chronic lung infections (Bennani Guebessi and Karkouri, 2016; Isnard et al., 2016; Zhou et al., 2012). Furthermore, FAN1 has been implicated in diseases of DNA triplet repeat expansion, such as Huntington’s disease (Bhatia et al., 2025). *In vitro*, FAN1 can antagonize MutSβ/MutLγ-mediated CAG repeat expansion through an interaction with DNA-bound PCNA (Li et al., 2025; Phadte et al., 2023; Senoussi et al., 2025).

The role of FAN1 in ICL processing has been obscured by the fact that FAN1 depletion does not affect the unhooking of plasmid-based ICLs in *Xenopus laevis* nucleoplasmic egg extracts, a common system used to probe ICL repair mechanisms (Klein Douwel et al. 2014). These extracts, however, contain other nucleases, including DNA Crosslink Repair 1A (SNM1A/DCLRE1A). SNM1A has both endonuclease and 5′ to 3′ exonuclease activity and has been shown to unhook ICLs downstream of nicked or 5′ DNA flaps *in vitro* (Buzon et al., 2018; Hejna et al., 2007; Sengerova et al., 2012; Wang et al., 2011). It localizes to ICLs via interaction with ubiquitylated PCNA, and its deficiency has been shown to cause selective sensitivity to ICL-inducing agents in cells but no appreciable phenotype in the mouse (Dronkert et al., 2000; Ishiai et al., 2004; Yang et al., 2010). Outside of replication-coupled ICL repair, SNM1A has been implicated during transcription-coupled ICL repair and double-strand break (DSB) repair through interactions with CSB and PCNA, respectively (Iyama et al., 2015; Swift et al., 2024).

Previous work from our lab has shown that depletion of SNM1A by shRNA increased sensitivity of *Fan1*^−/−^ mouse embryonic fibroblasts (MEFs) to ICL-inducing agents, albeit not to the level of SLX4 deficiency (Thongthip et al., 2016). Thus, we first postulated that SNM1A may be functionally redundant with FAN1. Based on these *ex vivo* data, we hypothesized that the combination of FAN1 and SNM1A deficiency would result in an *in vivo* bone marrow phenotype similar to FA. To test this we generated *Fan1^−/−^ Snm1a^−/−^* double knockout (dKO) mice. We show that deficiency of both FAN1 and SNM1A gives rise to synergistic hypersensitivity to ICL-inducing agents exceeding that observed in FA pathway-deficient cells. The double knockout mice did not exhibit bone marrow failure, even under conditions of induced hematopoietic stress by multiple cycles of treatment with the viral mimetic polyinosinic polycytidylic acid (pI:pC), which induces bone marrow failure in FA-deficient mice (Walter et al., 2015). We observe only mild changes in the hematopoietic compartment in the *Fan1^−/−^ Snm1a^−/−^* mice. However, the combined deficiency of SNM1A and FAN1 leads to early-onset karyomegaly in both the liver and kidney, which is more profound than that observed in Fan1-deficient mice, and is absent in SNM1A-deficient mice.

## Methods

### Generation of knockout mice and embryonic fibroblast cell lines

All studies involving mice were approved by The Rockefeller University Institutional Animal Care and Use Committee (IACUC). Sperm from *mSnm1a* knockout mice was acquired from Roland Kanaar’s lab and was used to fertilize oocytes from C57BL/6J wild type mice by *in vitro* fertilization, and the resultant heterozygous progeny were backcrossed for four to five generations (Supplemental Fig. S1A-B) (Dronkert et al., 2000). *Snm1a^+/−^* mice were bred to *Fan1^+/−^* mice that were previously engineered by our lab to generate double knockouts (Supplemental Fig. S1A-B) (Thongthip et al., 2016). Genotyping was carried out by duplex PCR (*mFan1^ΔEx3&4^* vs *mFan1^WT^*, or *mSnm1a^hyg^* vs *mSnm1a^WT^*) on DNA extracted from mouse tail biopsy samples digested overnight in Direct PCR Tail Lysis Reagent (Tail) (Viagen) supplemented with 0.4 mg/mL Proteinase K. *Fan1* genotyping was performed by duplex PCR with *mFan1^ΔEx3&4^* (i.e., mutant allele) *vs*. wild type allele primers (Supplemental Fig. S1D, Table S1).

MEFs were harvested from wild type, *Fan1^−/−^*, *Snm1a^−/−^*, *Fancd2^−/−^, and Fan1^−/−^ Snm1a^−/−^* E13.5 embryos, cultured in DMEM supplemented with 15% FBS, penicillin/streptomycin, nonessential amino acids, and GlutaMAX (Life Technologies) under hypoxic (3% O_2_) conditions, and immortalized with HPV16 E6/E7 using retroviral transduction with MSCV-HPV16-E6E7-Neo. Human fibroblasts were immortalized with HPV16 E6/E7 and hTERT and were grown as described for MEFs. Genotyping was carried out by duplex PCR as described above (Supplemental Fig. S1E).

### Mutagenesis and cloning

Nuclease-dead FAN1 (*FAN1^D960A^*, referred to in the text as *FAN1^ND^*), MIP-box mutant FAN1 (*FAN1^Y129,F130^*, referred to in the text as *FAN1^MM^)*, and the combined nuclease-dead FAN1 MIP-box mutant (*FAN1^Y129,F130, D960A^*, referred to in in the text as *FAN1^MM,ND^*) were generated using the QuikChange Multisite-Directed Mutagenesis Kit (Agilent) with pENTR-FAN1 (WT) cDNA generated previously by our lab (Thongthip et al., 2016). Mutagenesis primers are listed in Table S2. FAN1 variant cassettes were cloned into retroviral vectors by Gateway Cloning using LR Clonase (ThermoFisher).

### Complementation of A1170-22 *FAN1^−/−^* fibroblasts and MEFs

A1170-22 *FAN1^−/−^* fibroblasts have been previously described (Zhou et al., 2012). To generate A1170-22 *FAN1^−/−^* fibroblasts complemented with FAN1 variants, HEK293T cells were transfected with MSCV-*FAN1*-Puro variant constructs (or MSCV empty vector), VSV-G and Gag/Pol, using TransIT transfection reagent (Mirus Bio) according to the manufacturer’s instructions. Packaged virus was collected 24, 36, and 40 hours post transfection, filtered through a 0.45 µm filter, and used to transduce A1170-22 *FAN1^−/−^* cells after the addition of 8 µg polybrene per mL of media. The media were changed 16 hours later, which was followed by selection using 2 µg of puromycin per mL of media. After one week, the puromycin level was decreased to a maintenance level of 0.5 µg/mL indefinitely. Similarly, *Fan1^−/−^ Snm1a^−/−^* MEFs were complemented using the same strategy.

### Sensitivity assays

2.5×10^4^ cells were plated in six-well plates in triplicate on day 0. Mitomycin C (MMC) or cisplatin was added 24 hours later at the indicated doses (day 1). Cells were split on day 4 and harvested and counted on day 7 using a Z2 Coulter Counter (Beckman Coulter).

### Chromosome breakage assays

3.5×10^4^ MEFs were plated on day 0. After 24 hours, media were replaced with media containing 0 nM, 10 nM, or 50 nM of MMC. 48 hours after treatment, the media were replaced with media containing 167 ng/mL of colcemid and the cells were incubated for two hours. The cells were then harvested, pelleted, and resuspended in pre-warmed 75 mM KCl, incubated at 37°C for 15 minutes, and fixed overnight in 3:1 methanol:glacial acetic acid. The fixed cells were dropped onto slides from ∼60 cm and air dried for 60 minutes at 40°C. The slides were stained with 6% Karyomax Giemsa (Life Technologies) in GURR buffer (Life Technologies) for 3 minutes, rinsed with GURR buffer, then with double-distilled H_2_O, and air dried at room temperature for 60 minutes before imaging using Metasystems Metafer software. Breaks were calculated as follows: fragment = 1, terminal deletions = 1, full-width gaps = 1, radials = 1 per centromere, centric rings = 2 (+ 1 per centromere), double minute = 2.

### Cell cycle analysis

2.5×10^5^ MEFs were plated on day 0 and the media were replaced with media containing 0 nM, 10 nM, or 50 nM of MMC after 24 hours. 48 hours after MMC treatment, the cells were harvested, pelleted, and washed in 1% FBS in PBS, fixed in ice cold 70% ethanol in PBS, and incubated for one hour at −20°C. The cells were then washed in cold 1% FBS in PBS, resuspended in cold 1% FBS in PBS supplemented with 150 µg/mL RNAse +/− 1% propidium iodide, and incubated on ice for 15 minutes before analysis on a BD LSR II cell analyzer.

### Histology

Immediately after humane euthanasia, the kidneys, livers, and femurs of mice were harvested and fixed in 10% formalin. The organs were embedded in paraffin, sectioned, mounted onto slides and stained with hematoxylin and eosin (H&E) by the Memorial Sloan Kettering Cancer Center Laboratory of Comparative Pathology. The histology slides were scanned by the Memorial Sloan Kettering Cancer Center Molecular Cytology Core Facility. Detection of cells and nuclear size in liver and kidney was performed using QuPath 0.4.1 for macOS. This was carried out using the Hematoxylin OD image setting, and the minimum pixel setting for our scans: 0.24309 µm^2^/pixel. Background nuclear radius was set to 5 µm. Otherwise, the software defaults were used for all other settings. Raw cell annotations were exported to MATLAB for analysis (https://github.com/asmogorzewskalab/FAN1_QuPath_Batch_Analysis_Manager). The karyomegaly threshold for kidney and liver samples was set at two standard deviations above the mean nuclear area of the wild type samples since the distributions were normal (with a slight right skew). The size distribution in the liver sample cells was trimodal, so the threshold for these cells was set immediately to the right of the inflection point after the third mode in the wild type samples.

### Bone marrow stress study

The protocol was adapted from Walter *et al*. (Walter et al., 2015). 2-month-old mice were treated with 5 mg/kg pI:pC using intraperitoneal injection (IP) two times per week for four weeks, then permitted to recover for four weeks. This cycle was repeated for a total of six cycles (12 months), with complete blood count with differential (CBC) collected at the beginning of each cycle and at the end of the last cycle by retroorbital blood draw with heparin capillary tubes. Femurs were harvested and prepared as described above.

### Immunoblotting

3×10^6^ MEFs were plated in 15 cm plates with general media under hypoxic (3% O_2_) conditions and after 24 hours the media were replaced with media containing 0 µM or 1 µM of MMC. 24 hours after treatment, 1×10^6^ cells were harvested, pelleted, resuspended in 125 µL cold PBS, and sonicated on ice. 125 µL of 2x Laemmli buffer (Bio-Rad) supplemented with 5% β-mercaptoethanol was added, and the samples were heated to 95°C for 5 minutes before loading on a NuPage midi 3-8% tris-acetate gel (Invitrogen). The gel was run in Novex Tris-Acetate SDS running buffer (Invitrogen) at 90 V for 30 minutes followed by 120 V for two hours, then transferred overnight at 30 V in Novex Transfer Buffer (Invitrogen) supplemented with 10% methanol onto an Immobilon-P PVDF membrane (Millipore). Membranes were cut at ∼75 kDa (to separate FANCD2 from α-Tubulin) and blocked in 5% milk (TBS supplemented with Tween 0.1% and 5% powdered milk) for one hour, washed three times in TBST (TBS supplemented with Tween 0.1%), and incubated with primary antibodies for two hours at room temperature as follows: anti-FANCD2 polyclonal antibody raised in rabbit (NB100-182 Lot C, Novus Biologicals) 1:1000 in 5% milk, or anti-α-Tubulin monoclonal antibody raised in mouse (T9026, Sigma Aldrich, Batch 047M4789V) 1:5000 in 5% milk. Membranes were washed three times in TBST for five minutes, treated with corresponding secondary antibody at 1:5000 in 5% milk and incubated for one hour at room temperature. Membranes were washed three times in TBST for 10 minutes and developed using the Western Lightning Plus kit (PerkinElmer) for one minute before imaging.

## Results

### FAN1 and SNM1A are synergistically protective against chemically induced ICLs

To probe the redundancy between FAN1 and SNM1A in interstrand crosslink repair, we engineered *Fan1^−/−^ Snm1a^−/−^* double knockout mice on a C57BL/6J background using *mSnm1a^−/−^* mice and *Fan1^−/−^* mice (Dronkert et al., 2000; Thongthip et al., 2016). The breeding schematic is shown in Supplemental Fig. S1A and B. The dKO mice were smaller by weight but otherwise exhibited no macroscopically obvious abnormal phenotype by 12 months of age (Supplemental Fig. S1C). We confirmed the genomic knockout in both mice and derived MEFs by genotyping both *Fan1* and *Snm1a* loci (Supplemental Fig. S1D and S1E). Sensitivity of wild type (WT), *Fan1^−/−^*, *Snm1a^−/−^*, and *Fan1^−/−^ Snm1a^−/−^* MEFs treated with either of two ICL-inducing agents, mitomycin C (MMC) or cisplatin, was compared with that of *Fancd2^−/−^* MEFs which lack Fanconi anemia pathway function. Under the conditions tested, *Snm1a^−/−^* MEFs were not sensitive to MMC or cisplatin while *Fan1^−/−^* MEFs were mildly sensitive to both agents as shown previously (Thongthip et al., 2016). However, the *Fan1^−/−^ Snm1a^−/−^* MEFs exhibited synergistic sensitivity to MMC and to cisplatin (Figure 1A-C). Intriguingly, treatment of these dKO cells with either of the ICL-inducing drugs resulted in even more sensitivity than the FA pathway-deficient cells. Complementation of dKO cells with wild type *SNM1A* or *FAN1* cDNAs recapitulated single knockout sensitivity; *Fan1^−/−^ Snm1a^−/−^* MEFs complemented with *SNM1A* phenocopied *Fan1^−/−^* MEFs while *Fan1^−/−^ Snm1a^−/−^* MEFs complemented with *FAN1* phenocopied *Snm1a^−/−^* MEFs (Supplemental Fig. S1F).

**Figure 1.**
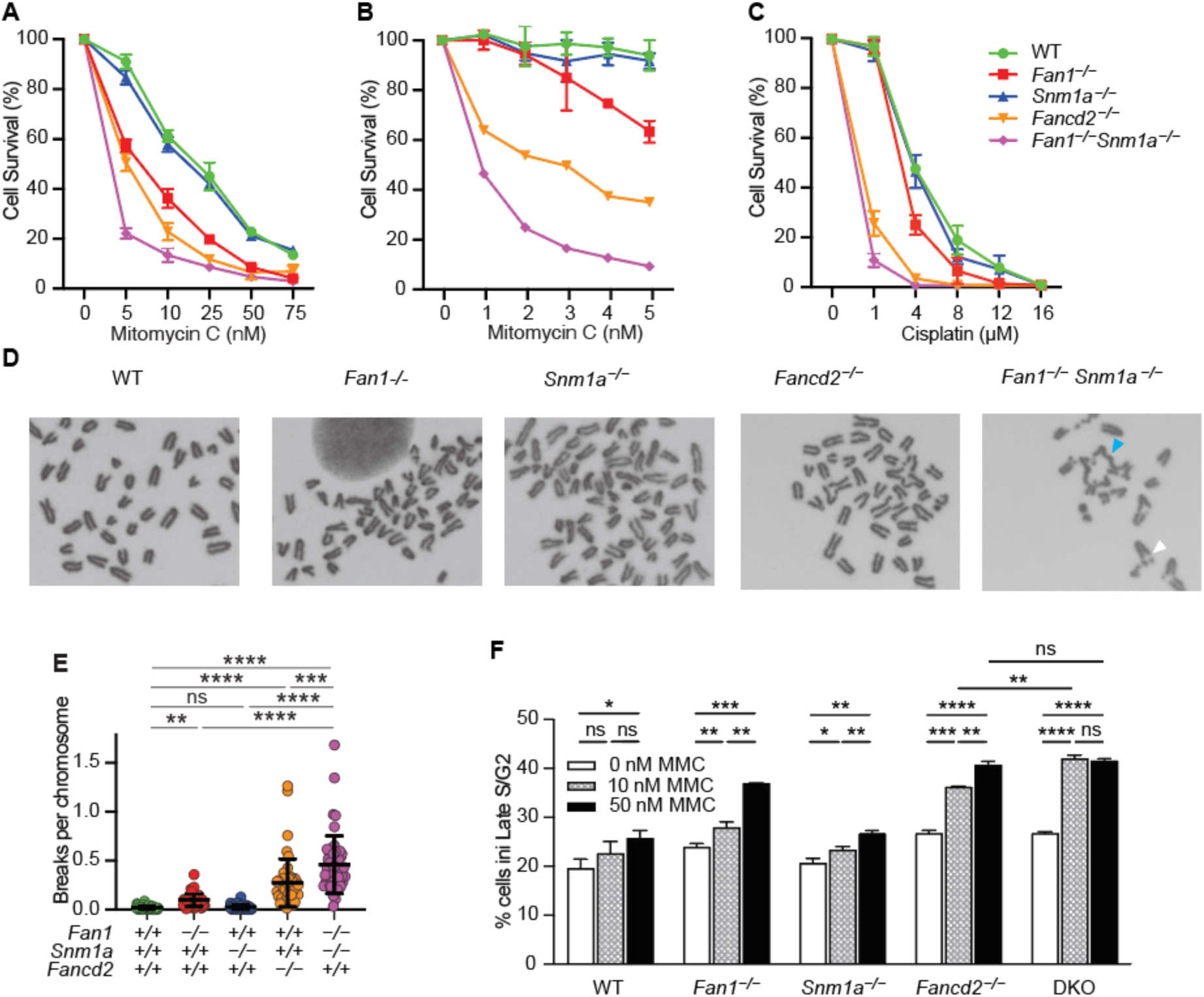
FAN1 and SNM1A are synergistically protective against induced DNA interstrand crosslinks. (A) Cellular sensitivity of immortalized mouse embryonic fibroblasts (MEFs) of the indicated genotypes to mitomycin C (MMC). (B) Same as in A but cells were treated with lower doses of MMC. (C) Same as in A but cells were treated with cisplatin. (D) Examples of chromosome breakage in the indicated MEFs. Cells were treated with 10 nM MMC. An example of a gap (white arrowhead) and a complex radial (cyan arrowhead) are indicated. (E) Quantification of breaks per chromosome. N = 50. Mean and 1 SD are indicated. Analysis: Unpaired t test with Welch’s correction, ns = not significant, ** P < 0.01, *** P < 0.001, **** P < 0.0001. (F) Cell cycle analysis in MEFs treated in triplicate with MMC for 48 hours as indicated, then stained with propidium iodide to measure DNA content and analyzed by flow cytometry. dKO = *Fan1^−/−^ Snm1a^−/−^*. Analysis: Unpaired t test with Welch’s correction, ns = not significant, ** P < 0.01, *** P < 0.001, **** P < 0.0001. Also see Figures S2 and S3.

We next performed a chromosome breakage assay, comparing untreated cells to those treated with 50 nM MMC for 48 hours. The untreated FA pathway-deficient and dKO cells exhibited a mild increase in chromosomal aberrations relative to WT, while breakage in the *Fan1^−/−^* and *Snm1a^−/−^* cells was negligible (Supplemental Fig. S2A). In the MMC-treated set, however, the *Fan1^−/−^ Snm1a^−/−^* cells exhibited profound chromosomal aberrations with highly complex poly-radial structures involving multiple chromosomes (Supplemental Fig. S2B-C). In fact, the aberrations were so abundant that they could not be individually quantified. Rather, the number of metaphase spreads with >20 breaks was counted for each condition, revealing that significantly more *Fan1^−/−^ Snm1a^−/−^* cells featured more than 20 breaks than *Fancd2*-deficient cells (83.3% vs. 23.3% of the spreads, Supplemental Fig. S2B). To more accurately quantify the differences in levels of chromosomal breakage, we repeated this assay using a lower dose of MMC (10 nM), thus enabling scoring of individual events. Under these conditions, we observed that *Fan1^−/−^* cells exhibited more aberrations than WT cells (5-fold change), while the difference between *Snm1a^−/−^* and WT cells was not significant (Fig. 1D and E). The *Fan1^−/−^ Snm1a^−/−^* dKO cells exhibited significantly more breaks than *Fancd2^−/−^* cells (1.7-fold change; Fig. 1E). Taken together, these data indicate that FAN1 and SNM1A act synergistically during ICL repair and that the combined deficiency of FAN1 and SNM1A results in an even greater ICL repair defect than FA-pathway deficiency.

### FAN1 and SNM1A loss results in late S phase arrest without loss of FANCD2 monoubiquitylation

FA-deficient cells arrest in late S/G_2_ phase of the cell cycle after treatment with ICL-inducing agents due to replication stalling at unresolved ICLs (Akkari et al., 2001). To test whether the *Fan1^−/−^ Snm1a^−/−^* dKO cells similarly arrest in late S/G_2_, we assessed cell cycle in WT, *Fan1^−/−^*, *Snm1a^−/−^*, *Fancd2^−/−^*, and *Fan1^−/−^ Snm1a^−/−^* MEFs treated with 0 nM, 10 nM, or 50 nM MMC. The results showed significantly increased late S/G_2_ arrest in the dKO, *Fancd2^−/−^*, and *Fan1^−/−^*, but not the *Snm1a^−/−^* cells, relative to WT cells across all treatments (Fig. 1F, Supplemental Fig. S2D). At 10 nM, the dKO cells exhibited increased late S/G_2_ arrest relative to *Fancd2^−/−^* cells, while at 50 nM, the percentages of double knockout and *Fancd2*^−/−^ cells arrested in late S/G_2_ were comparable. These data are consistent with higher levels of unrepaired DNA damage being present in *Fan1^−/−^ Snm1a^−/−^* than in *Fancd2^−/−^* cells following treatment with low-dose MMC.

An essential step in the resolution of ICL-induced damage by the FA pathway is the monoubiquitylation of FANCD2 (Garcia-Higuera et al., 2001; Knipscheer et al., 2009; Taniguchi et al., 2002). We therefore assessed FANCD2 ubiquitylation in WT, *Fan1^−/−^*, *Snm1a^−/−^*, *Fancd2^−/−^*, and *Fan1^−/−^ Snm1a^−/−^* MEFs treated with 0 or 1 µM of MMC for 24 hours, as a proxy for FA pathway activity. The results showed robust FANCD2 ubiquitylation after MMC treatment in cells of all genotypes except *Fancd2^−/−^*, which lack FANCD2 expression (Supplemental Fig. S2E). These data indicate that FAN1 and SNM1A act downstream of this necessary step in the pathway.

### FAN1-MLH1 interaction is not required for ICL resistance

FAN1 has been implicated in mismatch repair-mediated ICL repair through its interaction with MLH1 (Cannavo et al., 2007; Kato et al., 2017; Smogorzewska et al., 2010). We asked whether the FAN1-MLH1 interaction is necessary for FAN1-mediated ICL repair. To address this, we compared the sensitivity of human FAN1-null A1170 KIN patient fibroblasts expressing WT FAN1 and three FAN1 mutants: *FAN1^MM^,* which does not interact with MLH1, *FAN1^ND^*, a nuclease dead mutant, and *FAN1^MM,ND^* which combines the two mutations (Goold et al., 2021). The results showed that the *FAN1^MM^* mutant conferred wild-type levels of resistance to MMC, while the control cells (vector only) and the cells expressing nuclease-dead mutants were sensitive to ICL-induced damage (Supplemental Fig. S2F-H). These data demonstrate that FAN1-MLH1 interaction is not required for FAN1-mediated ICL resistance.

### Combined loss of FAN1 and SNM1A gives rise to enhanced kidney and liver karyomegaly but not bone marrow failure

We and others have shown that renal tubule epithelial cells and hepatocytes in *Fan1^−/−^* mice develop karyomegaly, but do not exhibit spontaneous bone marrow failure (Lachaud et al., 2016b; Thongthip et al., 2016). *Snm1a*-deficient C57BL/6J mice have been previously shown to have no overt phenotypes up to at least 12 months of age (Dronkert et al., 2000). Given the genetic interactions in cells lacking FAN1 and SNM1A proteins, we evaluated whether the loss of both would exacerbate the karyomegaly observed in the *Fan1* knockout mouse or cause spontaneous bone marrow failure. To test for the presence of karyomegaly, we harvested kidneys and livers from 12-month-old WT, *Fan1^−/−^*, *Snm1a^−/−^*, *Fan1^−/−^ Snm1a^−/−^* mice, and from three-month-old *Fan1^−/−^ Snm1a^−/−^* mice. We defined karyomegaly as nuclear size greater than two standard deviations above the mean WT nuclear size in the same tissue. In the kidney, levels of karyomegaly were overall greater in the renal cortex than the medulla (Fig. 2; Supplemental Fig. S3A, B). The liver exhibited overall greater levels of karyomegaly than the kidney (Fig. 2; Supplemental Fig. S3C). In the renal cortex and the liver, the dKO mice exhibited more karyomegalic cells at three months than the 12-month-old wild type mice (6.1-fold change in the cortex, 2.9-fold change in the liver; Fig. 2; Supplemental Fig. S3). We observed examples of extreme karyomegaly (>100 µm^2^ to >250 µm^2^) in cells along specific proximal tubules in the renal cortex of 12-month-old dKO mice (Supplemental Fig. S3). Statistically significant increases in the number of cells displaying karyomegaly were only observed in the dKO mice (Fig. 2). These data show that FAN1 and SNM1A act synergistically to prevent karyomegaly in the kidney and liver.

**Figure 2.**
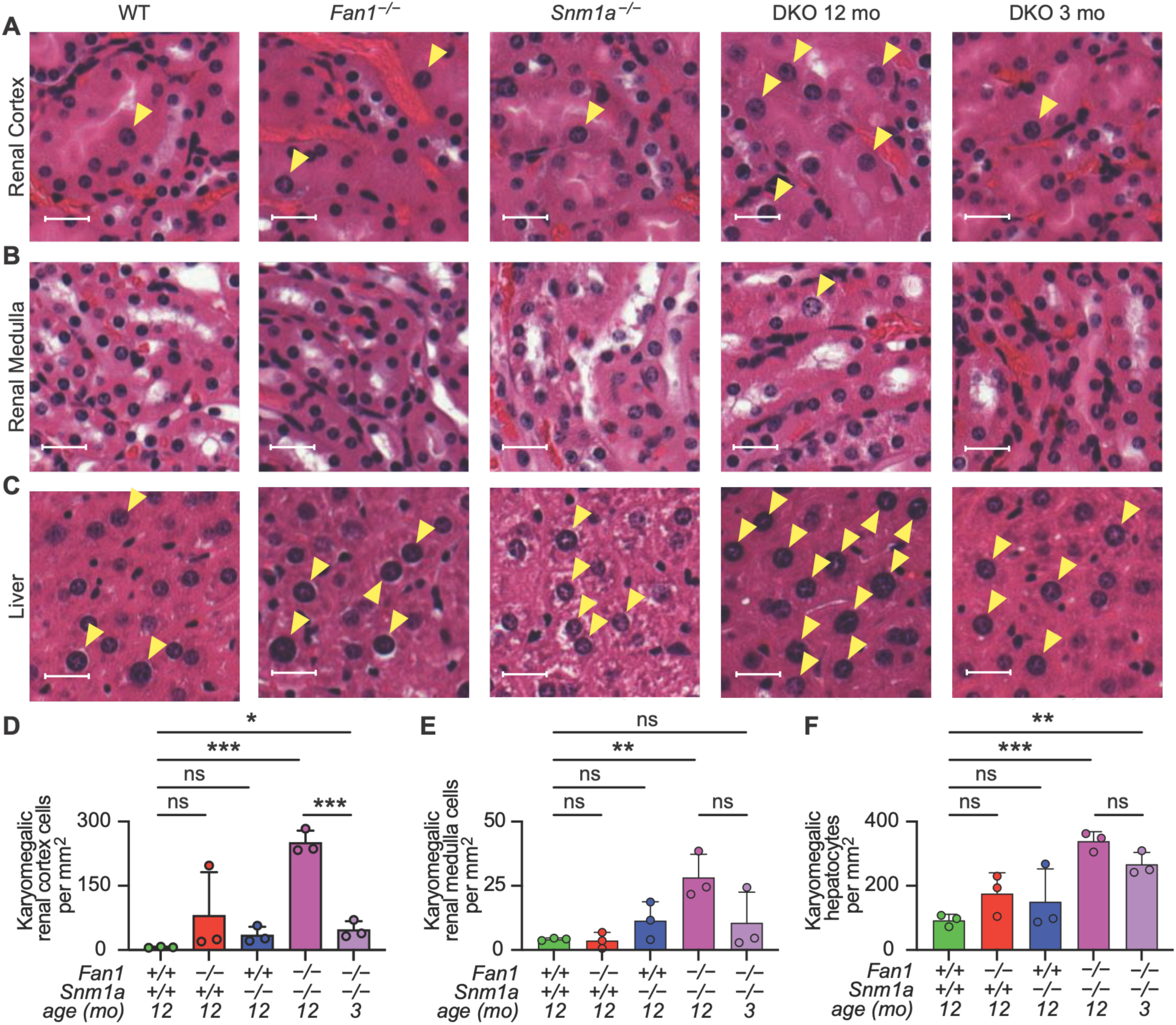
Loss of Fan1 and Snm1a gives rise to karyomegaly in kidney and liver. Representative micrographs showing H&E-stained sections of kidney and liver from 12-month-old wild type, *Fan1^−/−^*, *Snm1a^−/−^*, *Fan1^−/−^ Snm1a^−/−^*, and 3-month-old *Fan1^−/−^ Snm1a^−/−^* C57BL/6J mice. (A) Renal cortex. (B) Renal medulla. (C) Liver. (D) Quantification of karyomegaly in renal cortex. Threshold was set at 45.4 µm^2^. (E) Quantification of karyomegaly in renal medulla. Threshold was set at 45.6 µm^2^. (F) Quantification of karyomegaly in liver. Threshold was set at 59.0 µm^2^. dKO = *Fan1^−/−^ Snm1a^−/−^.* All micrographs show 9.9×10^3^ µm^2^. Scale bars are 20 µm. All cell detections and measurements performed using QuPath. Analysis: Unpaired t test with Welch’s correction, ns = not significant, * P < 0.05, ** P < 0.01, *** P < 0.001. Yellow arrowheads indicate karyomegalic nuclei. Also see Supplemental Figure S3.

Bone marrow failure is not a feature of KIN, nor did it manifest in aged *Fan1^−/−^* mice unless the mice were treated with an ICL-inducing agent (Thongthip et al., 2016). However, given that *Fan1^−/−^ Snm1a^−/−^* cells are more impaired in ICL processing than FA-deficient (*Fancd2^−/−^*) cells (Fig. 1A), we asked whether the dKO mice develop bone marrow failure. Histological analysis of femurs harvested from 12-month-old WT and *Fan1^−/−^ Snm1a^−/−^* mice revealed no significant hematopoietic hypocellularity in the dKO mice (Fig. 3A and B). Taken together, the data show that loss of both FAN1 and SNM1A synergistically drives karyomegaly in the kidney and liver but does not spontaneously induce bone marrow failure.

**Figure 3.**
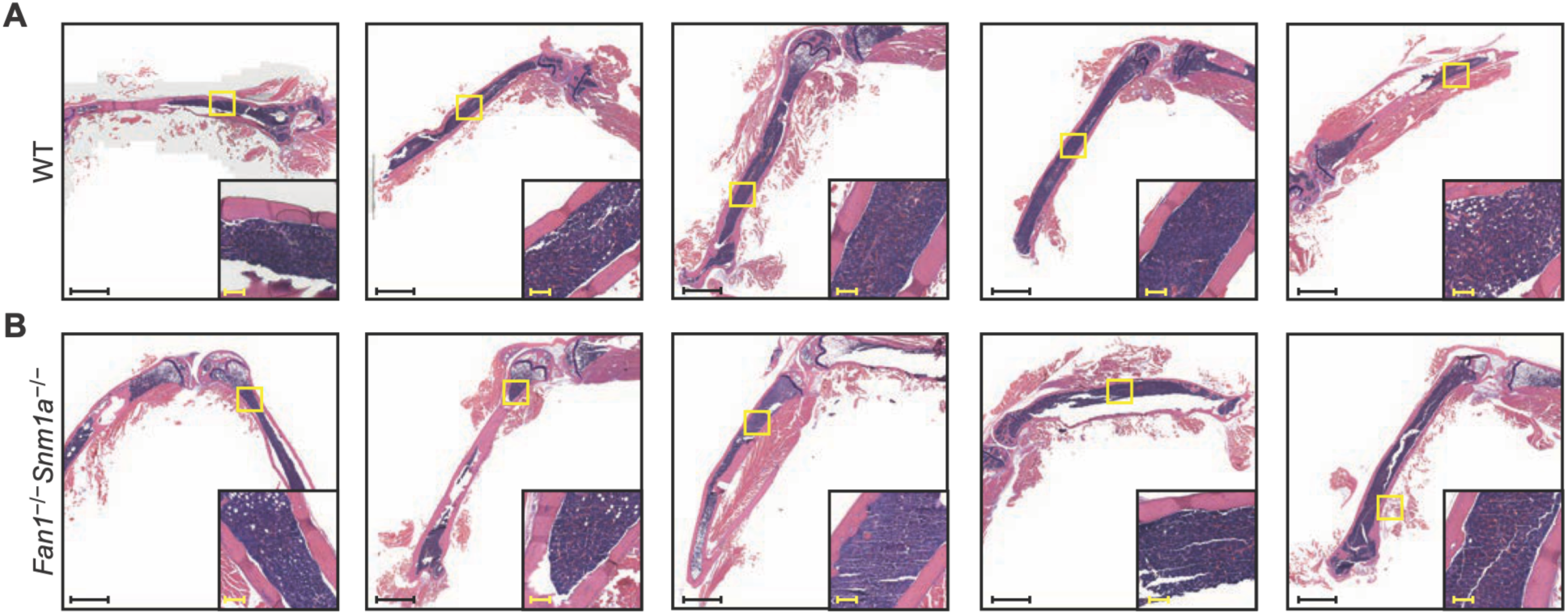
Loss of Fan1 and Snm1a does not drive bone marrow failure in 12-month-old mice. H&E-stained sections of femurs from 12-month-old C57BL/6J mice. (A) Wild type. (B) *Fan1^−/−^ Snm1a^−/−^*. dKO = *Fan1^−/−^ Snm1a^−/−^.* All whole-femur micrographs show 2.0×10^8^ µm^2^ with 1.4×10^6^ µm^2^ insets. Black scale bars are 2 mm. Yellow scale bars in insets are 200 µm.

### Forced hematopoietic stem cell dormancy/wake cycles cause reduced bone marrow function, but not bone marrow failure, in *Fan1^−/−^ Snm1a^−/−^* mice

*Fan1^−/−^* cells are sensitive to treatment with MMC, and *Fan1^−/−^* mice manifest marked bone marrow failure after systemic MMC treatment (Thongthip et al., 2016). Yet in the absence of a crosslink-inducing agent, neither the *Fan1^−/−^* nor the *Fan1^−/−^ Snm1a^−/−^* mice exhibited a strong bone marrow failure phenotype (Fig. 3). One explanation for the lack of a bone marrow failure phenotype in the *Fan1^−/−^ Snm1a^−/−^* mice might be that under laboratory conditions their hematopoietic stem cells (HSCs) are not challenged to undergo many divisions. Indeed, this has been shown in mice with deficiencies of the FA pathway, which only develop bone marrow failure after their HSCs are stimulated to reenter the cell cycle using a viral mimetic, polyinosinic polycytidylic acid (pI:pC) (Walter et al., 2015). To test whether *Fan1^−/−^ Snm1a^−/−^* mice exhibit a phenotype similar to that of FA-deficient mice when subjected to repeated activation of HSCs, we treated 2-month-old WT, *Fan1^−/−^*, *Snm1a^−/−^*, and *Fan1^−/−^ Snm1a^−/−^* mice with six cycles (12 months total) of 5 mg/kg of pI:pC twice a week via intraperitoneal injection for four weeks followed by a four week recovery period (Fig. 4A). Complete blood count with differential (CBC) revealed significant decreases in red blood cell count relative to WT in the dKO mice, though not to the level of anemia (Fig. 4B). CBC also revealed that the 12-month-old dKO mice exhibited a dampened lymphocyte expansion compared to that observed in 12-month-old WT mice (Fig. 4C). However, H&E staining of the femurs of these mice revealed no significant difference in hematopoietic cellularity across all genotypes (Supplemental Fig. S3F). Taken together, these data demonstrate that repeated forced exit of HSCs from dormancy in *Fan1^−/−^ Snm1a^−/−^* mice mildly impairs bone marrow function but does not induce bone marrow failure as described previously in *Fanca^−/−^* mice (Walter et al., 2015), under the conditions tested.

**Figure 4.**
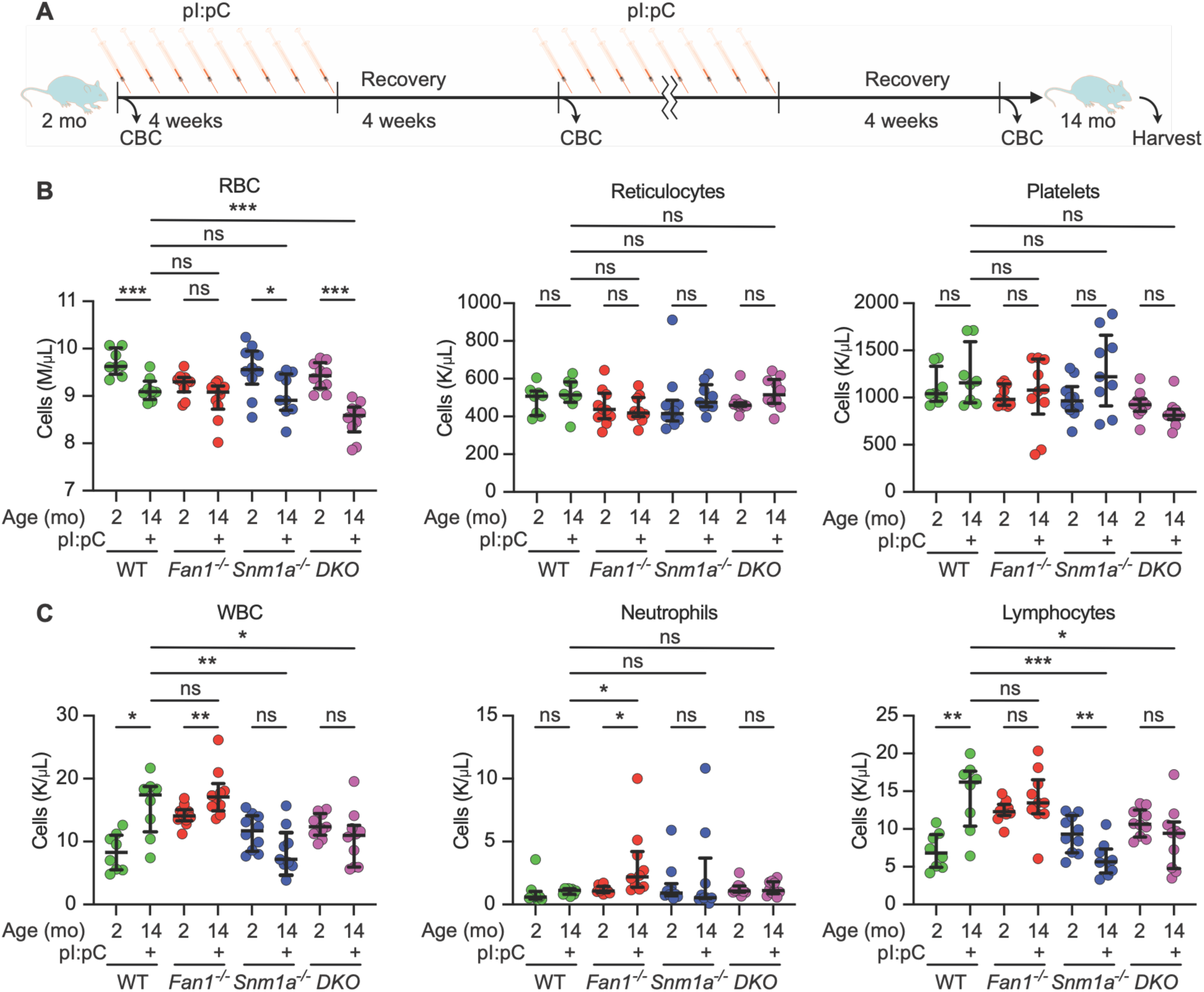
Chronic induced activation of hematopoietic stem cells causes reduced bone marrow function, but not bone marrow failure, in double knockout mice. (A) Schematic of the experimental approach. 2-month-old mice were treated twice per week for four weeks with 5 mg/kg polyinosinic polycytidylic acid (pI:pC), followed by four weeks of recovery. Cycle was repeated six times (12 months) until mice were 14 months old. Complete blood count with differential (CBC) was collected at the beginning of each cycle, and after the last cycle. Femurs were harvested after the last cycle. Seven wild type, ten *Fan1^−/−^*, nine *Snm1a^−/−^,* and eight *Fan1^−/−^ Snm1a^−/−^* C57BL/6J mice were used in this study. *B-C* CBC analysis for mice at two and 14 months. (B) Red blood cell count (RBC), reticulocytes, and platelet counts are shown. (C) White blood cell count (WBC), neutrophils, and lymphocyte counts are shown. dKO = *Fan1^−/−^ Snm1a^−/−^.* Unpaired t test with Welch’s correction, ns = not significant, * P < 0.05, ** P < 0.01, *** P < 0.001. dKO = *Fan1^−/−^ Snm1a^−/−^*. Median and interquartile range are indicated.

## Discussion

To test whether FAN1 and SNM1A act redundantly to protect cells from DNA damage, we generated mice deficient for both nucleases. MEFs derived from these dKO mice were hypersensitive to ICL-inducing agents, showing lower survival, greater accumulation of chromosome aberrations, and more pronounced cell cycle arrest than either single knockout. Unexpectedly, this hypersensitivity exceeded that of FA pathway-deficient cells. Thus, in the setting of exogenous ICL damage, the combined activity of FAN1 and SNM1A contributes at least as much protection as the FA pathway, and the FA pathway cannot substitute for it.

The most striking phenotype of *Fan1^−/−^ Snm1a^−/−^* mice was karyomegaly in the kidney and liver. We previously found that *Fan1^−/−^* mice develop progressive karyomegaly in these tissues, evident at 12 months and considerably more severe by 18 months (Thongthip et al., 2016). SNM1A-deficient MEFs, by contrast, were not sensitized to the low MMC doses (5–75 nM) that kill FAN1-deficient MEFs over six days, although the Kanaar lab reported increased death of *Snm1a^−/−^* MEFs relative to WT after one hour at far higher doses (∼1–7 mM) (Dronkert et al., 2000). Despite this modest single-mutant phenotype, adding SNM1A deficiency to FAN1 deficiency markedly accelerated disease: karyomegaly appeared in the liver as early as three months and was striking in both organs by 12 months. Both nucleases are therefore required to protect the liver and kidney, and the FA pathway is insufficient to do so. Consistent with this, FANCD2-deficient mice show no karyomegaly in kidney or liver unless additionally stressed by loss of ADH5 (Pontel et al., 2015), indicating that FAN1 and SNM1A repair this damage independently of the FA pathway.

The source of the DNA damage that drives karyomegaly in *Fan1^−/−^ Snm1a^−/−^* mice remains an open question. The liver and kidney clear toxic metabolites and circulating genotoxins, with most processed by the liver; within the kidney, the cortex is exposed to more of these metabolites than the medulla, since filtration into the renal tubules occurs there (Naved et al., 2022). Both gradients are mirrored in our data: karyomegaly was more pronounced in liver than kidney, and within the kidney more pronounced in cortex than medulla. Tubule epithelial cells with extreme karyomegaly were localized along proximal tubules in the cortex of dKO mice (Supplemental Fig. S4D). Together these observations suggest that metabolites generated elsewhere in the body contribute to the damage requiring FAN1 and SNM1A. It remains possible, however, that the damage arises cell-autonomously: metabolite processing and transport in the proximal tubule are highly energy-demanding, driving high rates of aerobic respiration and reactive oxygen species production (Wang et al., 2010). Kidney- and liver-specific knockouts will be needed to distinguish these possibilities.

Despite their marked ICL sensitivity in vitro, *Fan1^−/−^Snm1a^−/−^* mice showed no significant hematopoietic phenotype. Mice have generally been poor models of FA bone marrow failure: FA pathway-deficient animals develop hematopoietic phenotypes only when ALDH2 or ADH5 deficiency is also present, or after pI:pC treatment forces cell cycle entry (Garaycoechea et al., 2012; Pontel et al., 2015; Walter et al., 2015). In our hands, pI:pC treatment of dKO mice significantly reduced peripheral red blood cell numbers but did not produce bone marrow failure. We did not challenge the dKO bone marrow directly with ICL-inducing agents, but MMC treatment of *Fan1^−/−^* mice causes profound loss of bone marrow cells (Thongthip et al., 2016), and extrapolating from the sensitivity of dKO MEFs, dKO marrow would be predicted to be exquisitely sensitive to agents such as MMC.

The absence of a phenotype under endogenous damage alone, even after cell cycle stimulation, suggests that hematopoietic stem cells do not require FAN1 or SNM1A to support the FA pathway. One possibility is that the specific lesion requiring these nucleases does not arise when only endogenous aldehydes are present (Dingler et al., 2020; Jung and Smogorzewska, 2021; Wang et al., 2022). A second is that endogenous damage remains low enough for the core FA pathway to handle alone, with dependence on other nucleases emerging only once damage levels exceed its capacity, as in MMC-treated *Fan1^−/−^* mice, which do develop marrow failure.

A third possibility is that FAN1 and SNM1A, unlike the FA pathway, act mainly in cells that are not actively replicating. The expression patterns are suggestive: classical FA pathway proteins are highly expressed in bone marrow, lymph nodes, and testis, tissues with high proliferative indices, where FAN1 and SNM1A are low; conversely, FAN1 and SNM1A are high in the largely post-mitotic liver and kidney, where FA pathway proteins are expressed at very low levels (Uhlén et al., 2015; Zhou et al., 2012).

One caveat applies to the hematopoietic experiments: our pI:pC challenge did not include a parallel cohort of FA pathway-deficient mice. We therefore cannot exclude that under our conditions, including facility, pI:pC batch, genetic background, even FA-deficient mice would have failed to show the expected bone marrow failure. Side-by-side experiments across genotypes on an identical background will be needed to draw firm conclusions about the necessity and redundancy of FAN1 and SNM1A in the hematopoietic system. Additionally, competitive transplantation assays could test more rigorously whether *Fan1^−/−^ Snm1a^−/−^* stem cells are defective in reconstituting the hematopoietic system after irradiation.

## Acknowledgments

We thank the Smogorzewska laboratory members for their input and discussion of the manuscript. We thank Francis Lach for optimizing the chromosome breakage assay and Roland Kanaar for providing the *Snm1a* mutant mouse. We thank the staff of the Flow Cytometry Resource Center and Comparative Bioscience Center (The Rockefeller University), the Laboratory of Comparative Pathology (LCP) and the Molecular Cytology Cores (Memorial Sloan Kettering Cancer Center). This work was supported by grants from the National Heart Lung and Blood Institute (R01 HL120922 to A.S.) and CHDI Foundation. Mouse cartoon designed by Motifolio. C.S. and B.A.H. were supported by a Medical Scientist Training Program grant from the National Institute of General Medical Sciences of the National Institutes of Health, under award number: T32GM152349 to the Weill Cornell/Rockefeller/Sloan Kettering Tri-Institutional MD-PhD Program. R.R.W. was supported by an NRSA F32 from the NIDDK DK115144. P.D.R. was supported by the Anderson Center for Cancer Research Fellowship from The Rockefeller University and by F32 GM143866. C.L.W.M. was supported by the Charles H. Revson Foundation postdoctoral fellowship. The LCP (I.C.M) is supported by the Cancer Center Support Grant P30 CA008748.

## Author Contributions

C.S., R.R.W., C.L.W.M., B.A.H., P.D.R., and T.F.W. performed experiments. I.C.M. provided expert pathology analysis. C.S., R.R.W., and A.S. analyzed the results. C.S. and A.S. wrote the manuscript with input from the other authors. All authors edited and approved the manuscript.

## Supplemental data

### Supplemental Figures

**Figure S1.**
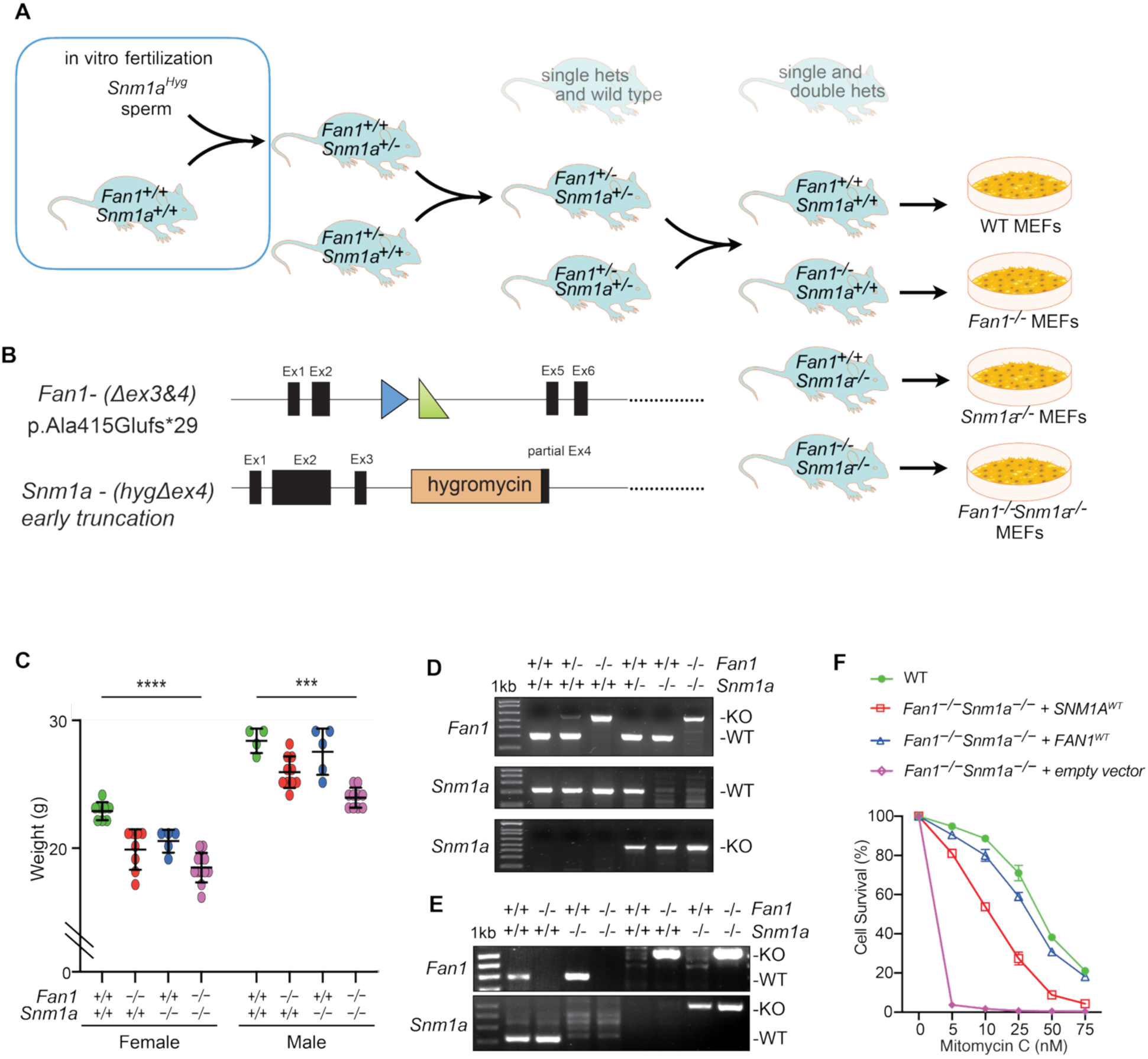
Generating the Fan1^−/−^ Snm1a^−/−^ double knockout mouse. (A) Schematic of breeding strategy to generate double knockout mice. (B) Schematic of *Fan1* knockout and *Snm1a* knockout mutant alleles used in this study. (C) Weights of three-month-old C57BL/6J mice of the indicated genotypes. (D) Gel electrophoresis of PCR products assessing the presence of wild type and mutant alleles in mouse tail biopsy samples from wild type, *Fan1^−/−^*, *Snm1a^−/−^*, and *Fan1^−/−^ Snm1a^−/−^* mice described in (A). (E) Gel electrophoresis of PCR products assessing the presence of wild type and mutant alleles in MEFs derived from wild type, *Fan1^−/−^*, *Snm1a^−/−^*, and *Fan1^−/−^ Snm1a^−/−^* mice. (F) Cellular sensitivity assays in wild-type and *Fan1^−/−^ Snm1a^−/−^* MEFs complemented with human wild-type FAN1, SNM1A or empty vector to mitomycin C (MMC).

**Figure S2.**
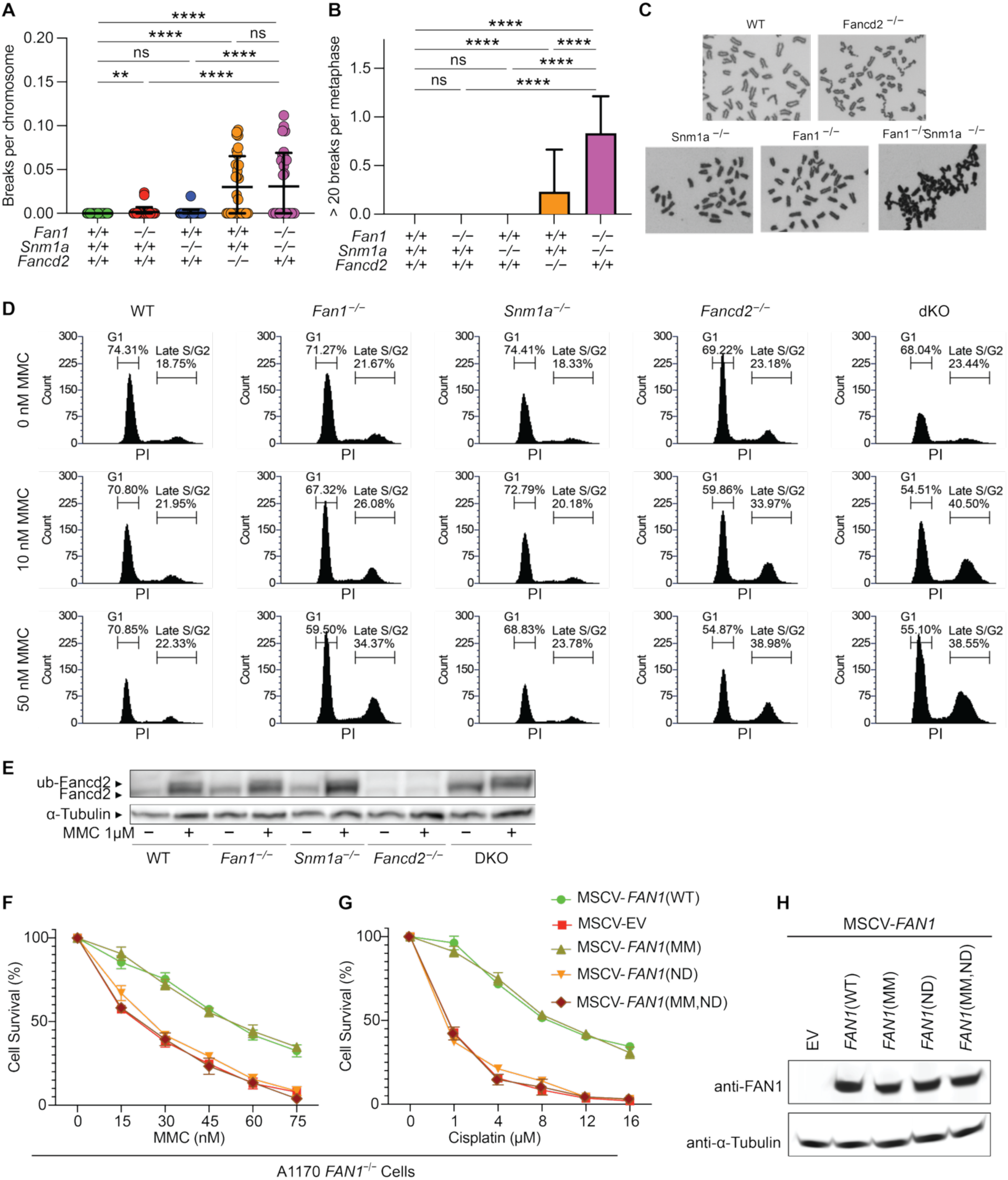
Further characterization of *Fan1^−/−^*, *Snm1a^−/−^*, and *Fan1^−/−^ Snm1a^−/−^* cells. (A) Breaks per chromosome in metaphase spreads of untreated MEFs of the indicated genotypes. N = 30. Mean and 1 SD indicated. Analysis: Unpaired t test with Welch’s correction, ns = not significant, **** P < 0.0001. (B) Proportion of metaphases containing more than 20 double-strand breaks (DSBs) for each cell line treated with 50 nM MMC. N = 30. Mean and 1SD indicated. Chromosome spreading of *Fan1^−/−^ Snm1a^−/−^* MEFs was very poor, presumably due to the majority of chromosomes being inappropriately joined. (C) Examples of metaphase spreads of MEFs treated with 50 nM MMC. *(D)* Cell cycle analysis of the indicated cells with different doses of MMC. (E) Western blot of MEF cells treated with MMC for 24 hours as indicated. Detection was performed with anti-FANCD2 antibody. Loading control was detected with an anti-α-Tubulin antibody. dKO = *Fan1^−/−^ Snm1a^−/−^. (F-G)* FAN1-MLH1 interactions are not required for FAN1-mediated resistance to interstrand crosslinks. Sensitivity assays to MMC (panel F), and Cisplatin (panel G) in *FAN1*-null A1170 human fibroblasts expressing murine retroviral vectors (MSCV) containing the indicated *FAN1* variant cDNA, or empty vector (EV), complemented back in. MM = MIP-box mutant (Y129A, F130A), which abrogates FAN1-MLH1 interaction. ND = Nuclease dead mutant (D960A). Error bars = 1SD. (H) Western blot of MSCV vectors expressing the indicated *FAN1* variant in *FAN1*-null A1170 cells.

**Figure S3.**
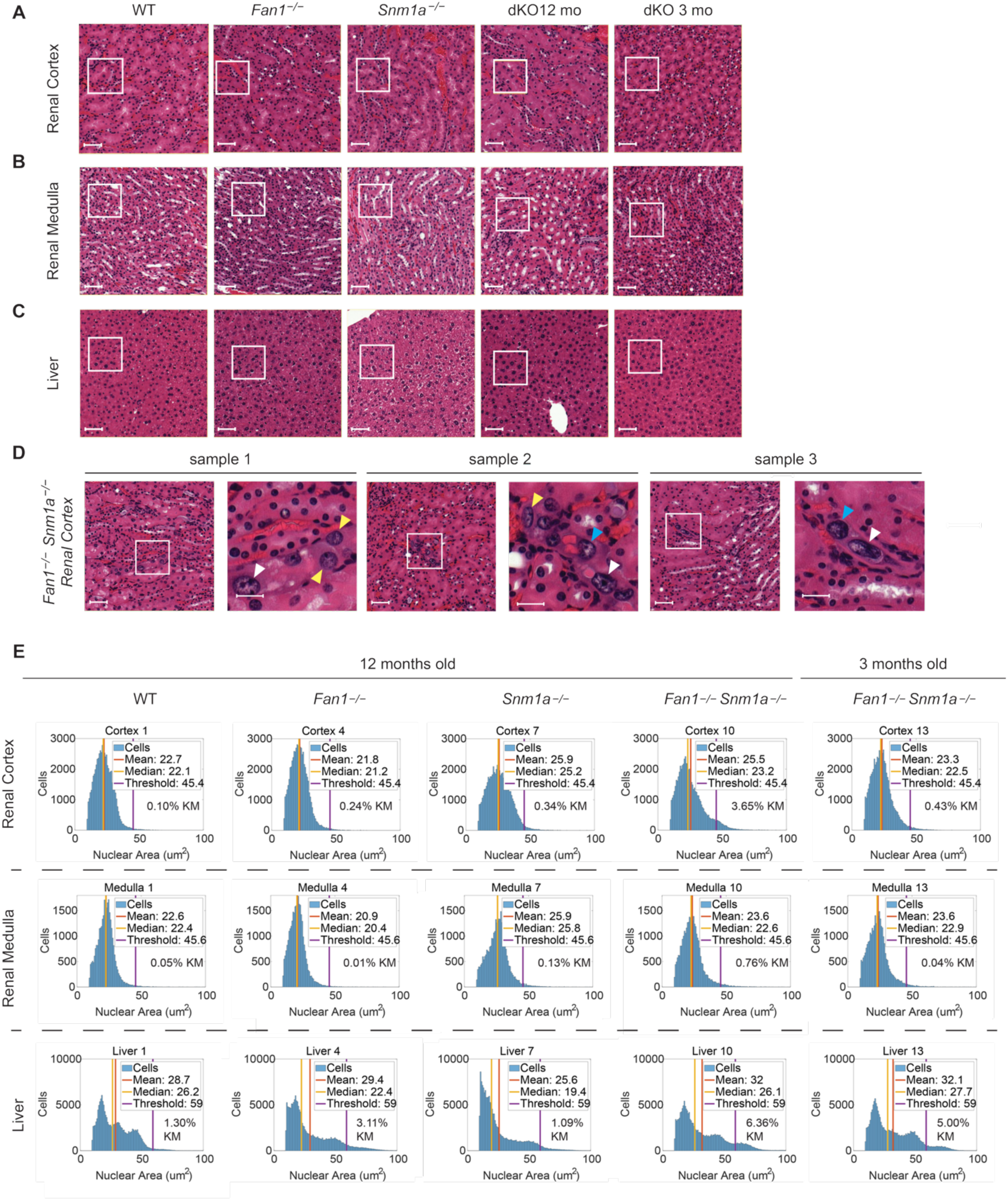
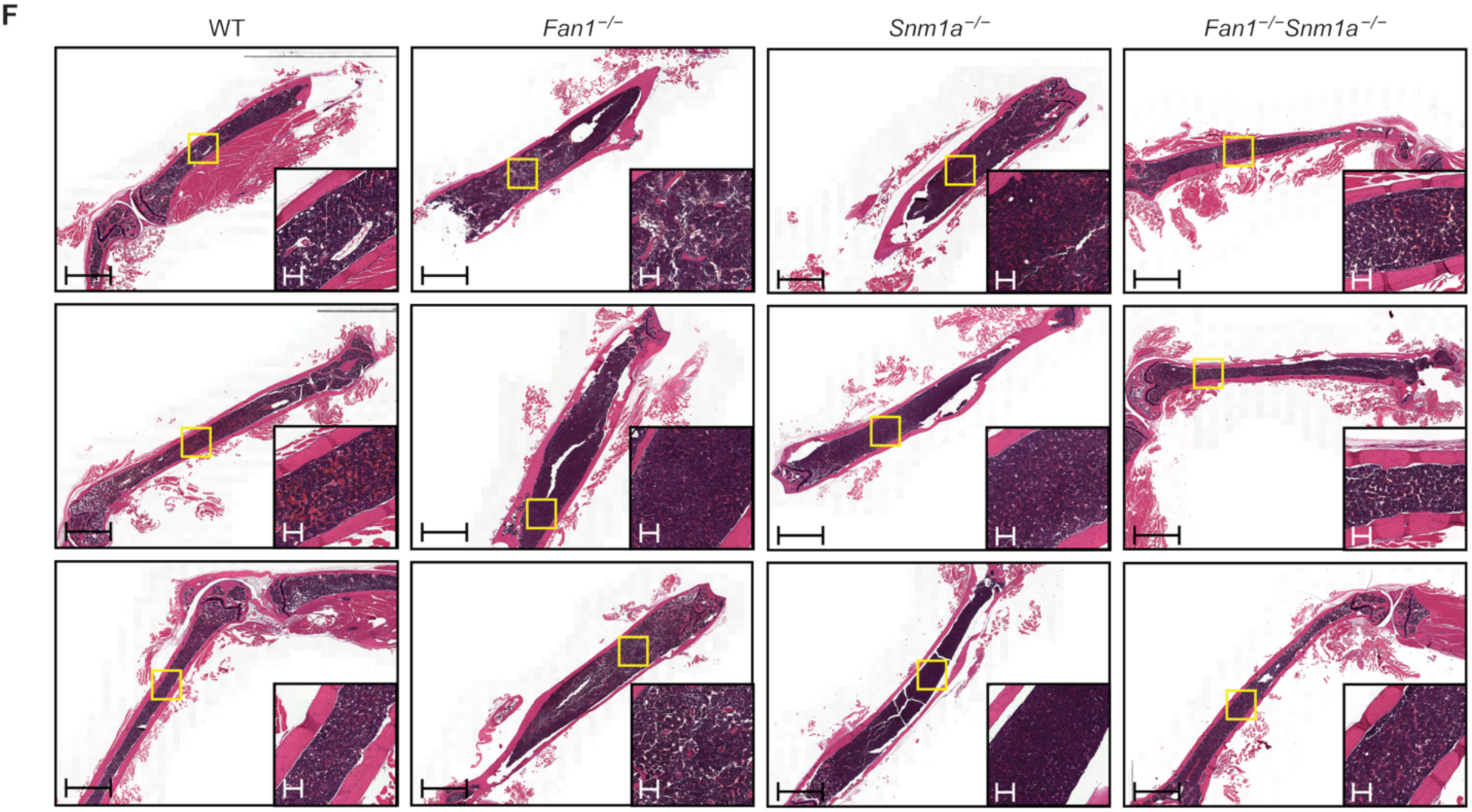
Loss of Fan1 and Snm1a give rise to karyomegaly in kidney and liver but no bone marrow hypocellularity. H&E-stained sections of kidney and liver from the indicated C57BL/6J mice. **(A)** Renal cortex. (**B)** Renal medulla. (**C)** Liver. dKO = *Fan1^−/−^ Snm1a^−/−^*. All micrographs show 1.4×10^5^ µm^2^ area. White boxes indicate 9.9×10^3^ µm^2^ details used in Figure 2. Micrograph scale bars are 50 µm. All raw quantification performed using QuPath. Data aggregation and analysis performed using MATLAB. Analysis: Unpaired t test with Welch’s correction, ns = not significant, * P < 0.05, ** P < 0.01, *** P < 0.001**. (D)** Three representative examples of H&E-stained sections of the renal cortex of *Fan1^−/−^ Snm1a^−/−^* C57BL/6J mice. (left) 1.4×10^5^ µm^2^ micrographs, scale bars are 50 µm. White boxes indicate 9.9×10^3^ µm^2^ details shown on (right). (right) 1.4×10^5^ µm^2^ details taken from white boxed area. Yellow arrows indicate nuclei > 100 µm^2^, cyan arrows indicate nuclei > 150 µm^2^, and white arrows indicate nuclei > 200 µm^2^. Scale bars are 20 µm. All cell detections and measurements performed using QuPath. **(E)** Representative example of nuclear size histograms for renal cortex, renal medulla, or liver component of H&E histology study in Figure 2D-F. KM = % karyomegalic cells. All cell detections and measurements performed using QuPath. Analysis of QuPath data carried out using MATLAB. **(F)** H&E-stained sections of femurs from 14-month-old C57BL/6J mice from the pI:pC experiment described in Figure 4A. All whole-femur micrographs are 2.0×10^8^ µm^2^ with 1.4×10^6^ µm^2^ detail insets. Black scale bars are 2 mm. White scale bars (in insets) are 200 µm.

### Supplemental Tables

**Table S1:**
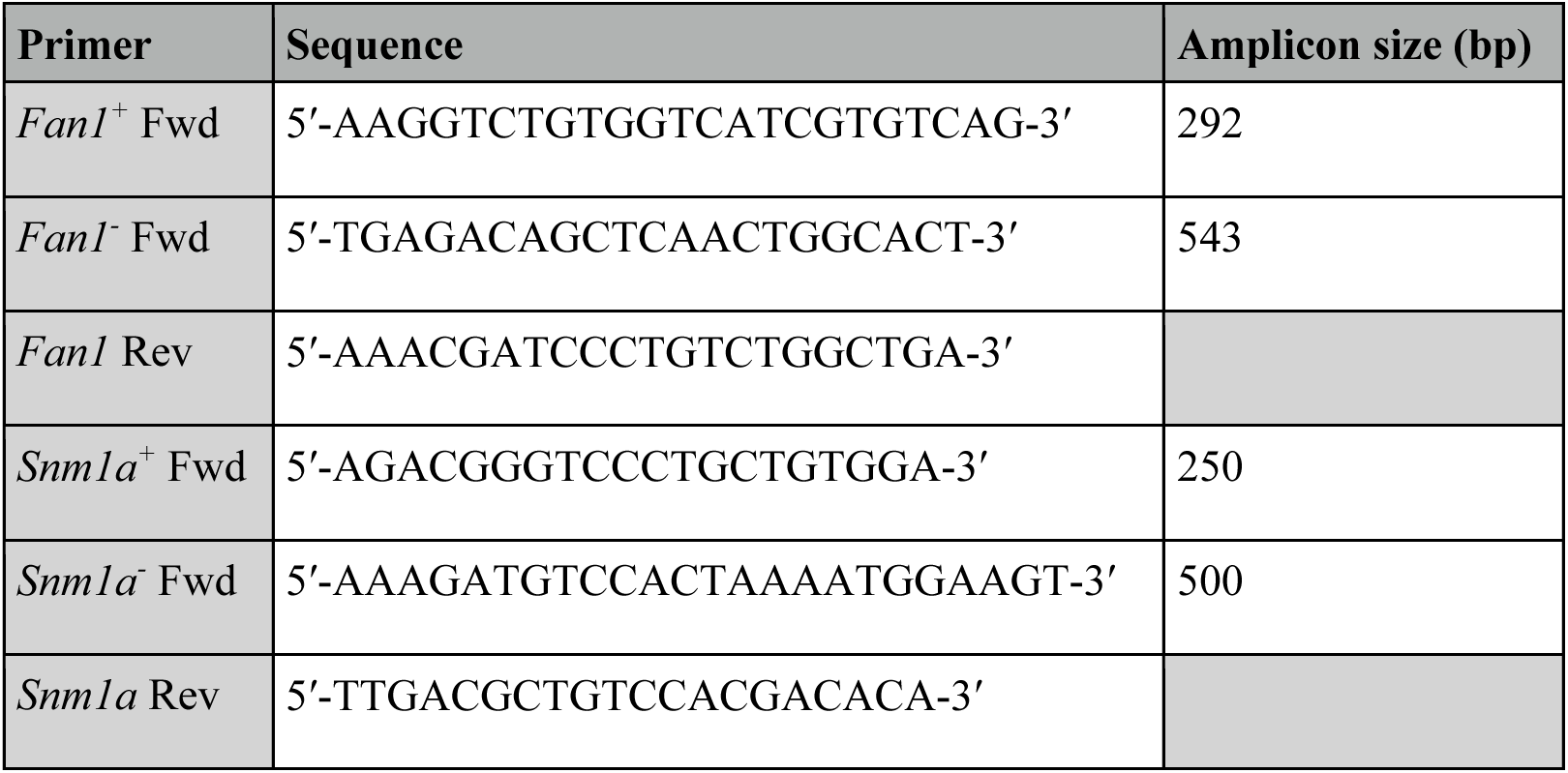
PCR primers used in genotyping *Fan1* and *Snm1a* mutant mice.

**Table S2:**
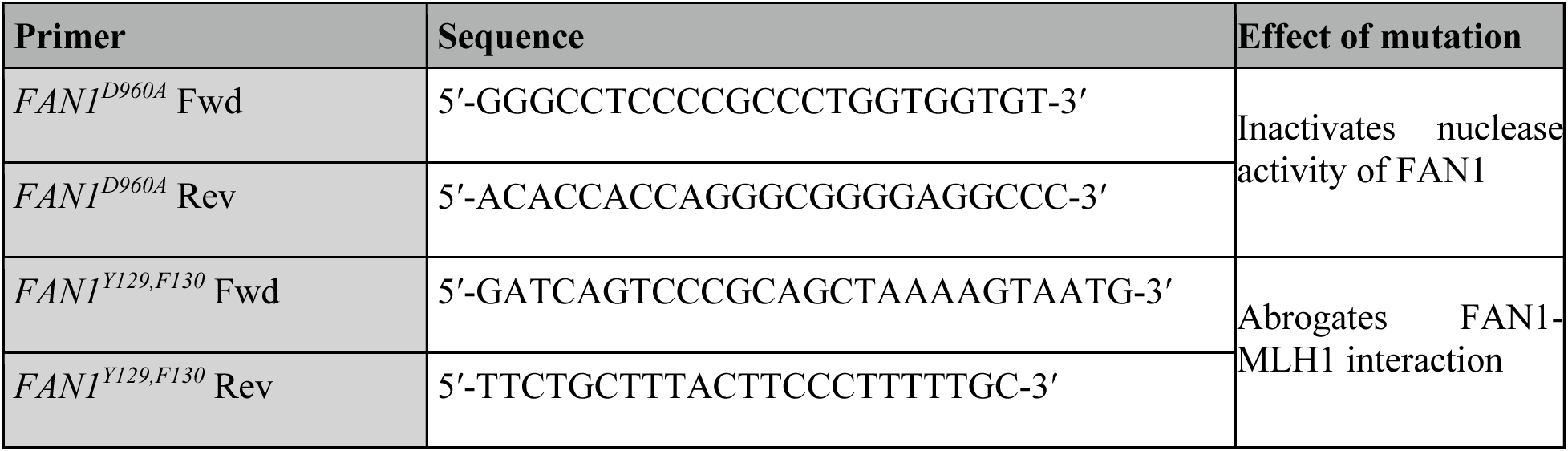
PCR primers used for site directed mutagenesis of *FAN1* cDNA.

**Table S3:** Plasmid List.

| **Plasmid** | **Origin** |
|---|---|
| pDONR233; spectinomycin resistant; Gateway | Vidal lab |
| pMSCVpuro-DEST (destination vector); chloramphenicol and ampicillin resistant; Gateway | Addgene,Plasmid# 119745 |
| pMSCV-FLAG-HA-EV-IRES-PURO | Wade Harper's lab<br>Also available on Addgene |
| pMSCV-FLAG-HA-FAN1-IRES-PURO | Smogorzewska Lab |
| pMSCV-FLAG-HA-FAN1(D960A)-IRES-PURO | This paper |
| pMSCV-FLAG-HA-FAN1(Y128A+F129A)-IRES-PURO | This paper |
| pMSCV-FLAG-HA-SNM1A-IRES-PURO | This paper |
| VSV-G; retroviral packaging | Mulligan lab<br>Also available on Addgene (Plasmid #8454) |
| Gagpol; retroviral packaging | Mulligan lab<br>Also available on Addgene (Plasmid #8449) |

